# Disease information across scales informs sensing system and deep learning model design for hyperspectral detection of plant diseases

**DOI:** 10.64898/2026.12.28.777158

**Authors:** Alwaseela Abdalla, Yuwei Yin, Olivia E. Todd, Kevin M. Dorn, Nimrod Carmon, Phuong D. Dao

## Abstract

Hyperspectral sensing enables plant disease detection from leaves to fields. However, whether observations at different sensing scales capture shared or complementary disease information remains unclear, leaving a gap in how models should represent and integrate observations across scales and which sensing scales to combine for reliable field-scale monitoring. Here we introduce a framework to test three hypotheses: disease information is shared across scales, scale-specific or both. We implement shared representation (SR), scale-specific representation (SSR) and shared–scale–specific representation (SSSR) models using a common neural backbone and assess disease discriminability, cross-scale transferability and multiscale complementarity. Using temporally matched leaf, ground-canopy and unmanned aerial system (UAS) observations of Rhizoctonia root and crown rot in sugar beet, we find evidence for both shared and scale-specific disease information. SR and the shared component of SSSR support cross-scale prediction. Combining scales improves detection under SSR and SSSR, particularly when UAS observations are included, with scale-specific features contributing most of the benefit under SSSR. These results establish a framework for identifying transferable and complementary disease information to guide sensor system and model design across sensing scales.

## Introduction

Plant diseases threaten crop productivity and food security, making early detection and spatially resolved monitoring essential for effective management^1^. Visual scouting and laboratory diagnostics can identify disease but are labor-intensive, difficult to repeat across large fields and poorly suited to continuous monitoring^2,3^. Hyperspectral sensing offers a non-destructive alternative by measuring infection-induced changes in plant physiology, biochemistry, and plant canopy structure across contiguous wavelengths^4-6^. Combined with deep learning, it has enabled disease-sensitive spectral patterns to be learned from leaf, ground-canopy (GC) and unmanned aircraft system (UAS) observations^7-10^. However, artificial intelligence models are mostly developed and evaluated at a single observation scale, and it remains unclear whether they learn disease information that is conserved across scales or information specific to the biological and spatial properties that manifest at each scale.

Observation scale changes both the composition of the measured signal and the manifestations of disease available to a model. Leaf spectral measurements predominantly capture physiological and biochemical responses^11^, whereas canopy observations additionally integrate plant canopy architecture, background mixing, atmospheric effects, and spatial heterogeneity^12^. Evidence from several pathosystems suggests that some disease-sensitive spectral responses are retained across scales. In potato late blight, red and red-edge features remained informative at both leaf and canopy scales^13^, and vegetation indices developed from airborne observations of *Xylella fastidiosa*-infected olive orchards transferred to Sentinel-2 satellite imagery^14^. Other responses, however, emerge or change with scale. In plants infected with wheat stripe rust, leaf and canopy measurements shared disease-sensitive spectral regions, but canopy observations contained additional near-infrared responses associated with structural organization^15^. Similarly, airborne observations of olive Verticillium wilt captured canopy damage and crown-level water stress that were not fully represented by leaf measurements^16^. Thus, multiscale observations may contain both conserved disease information and complementary scale-dependent manifestations.

This organization of disease information has direct consequences for multiscale learning. Domain adaptation aligns feature distributions and is appropriate when differences between scales primarily reflect sensor configuration, spectral sampling, observation geometry or background mixing^17-19^. If biologically informative scale-dependent responses are also present, however, complete alignment of feature distributions may suppress complementary information and cause negative transfer between scales and reduced recognition performance ^20-22^. Conversely, models that learn each scale independently can preserve scale-specific information but cannot explicitly identify conserved disease representations or exploit their interactions across scales^23,24^. This raises the question of whether disease representations should be aligned across scales, maintained separately or broken down into shared and scale-specific components. Although cross-scale alignment and transfer have been explored for plant disease recognition^18^, the organization of disease information across scales, and its implications for representation learning, remains insufficiently understood.

Rhizoctonia root and crown rot (RRCR) of sugar beet, caused by *Rhizoctonia solani* (*R. solani*), provides a biologically informative system for addressing this question. Infection often begins in the roots before producing foliar yellowing, wilting and canopy collapse in late-stage infections^25-27^. Therefore, leaf spectra are able to capture physiological responses induced by below-ground dysfunction, including reductions in foliar chlorophyll and changes across the visible–near-infrared region^26^. Near-ground canopy measurements capture these responses while additionally reflecting changes in canopy cover and structure^25^. UAS observations further integrate plant heterogeneity and the patchy spatial distribution of disease. Individual plant information has been shown to improve plot-level UAS collected RRCR assessment^28^. Therefore, measurements at all scales may reflect a common underlying infection process while revealing distinct physiological, structural and spatial components of each plant’s phenotype.

Here we ask whether RRCR has a disease representation that is shared across observation scales and whether scale-specific representations provide additional information for disease characterization. We evaluate three competing hypotheses. Under the shared-representation (SR) hypothesis, disease information is largely uniform across scales and scale-dependent variation should be removed through feature alignment. Under the scale-specific representation (SSR) hypothesis, each scale provides distinct disease information that should be learned independently. Under the shared–private representation (SSSR) hypothesis, each observation contains a conserved disease component together with complementary scale-specific components.

To test these hypotheses, we developed an experimental computational framework using temporally matched hyperspectral observations of *R. solani*-infected sugar beet acquired at the leaf, near-ground canopy and UAS canopy scales. Using a common convolutional neural network, bidirectional long short-term memory backbone, we implemented shared, scale-specific and shared–scale-specific representation learning strategies and evaluated them through within-scale classification, cross-scale transfer, multiscale fusion, and representation similarity analyses (Supplementary Table 1). We find that disease discriminative information is partially conserved across scales but is not fully captured by a completely aligned representation. Scale-specific components retain complementary information and improve disease characterization when adaptively integrated with the shared representation. These findings establish a framework for determining how biological information is organized across sensing scales and for building multiscale disease models that transfer conserved signals without discarding scale-dependent features of the disease phenotype.

## Methods

### Field experiment and disease assessment

To test our hypothesis, we designed a completely randomized field trial and collected a dataset from sugar beet lines inoculated with *Rhizoctonia solani* in 2024 at Colorado State University’s Agricultural Research, Development and Education Center (ARDEC; 40° 39′ 23″ N, 104° 59′ 43″ W), Fort Collins, Colorado, USA. Fort Collins sugar beet germplasm lines 20151020, a known RRCR susceptinle line, FC709-2, FC709-4, two RRCR resistant lines which share lineage, and FC607, a line with unknown response to RRCR were grown in 316 plots, with approximately 12 plants per plot. Each plot consisted of one 3.7 m row, with 0.76 m spacing between rows. Plants were inoculated at the 6–8 leaf stage with *R. solani* strain R9 using ground, R9-colonized hull-less barley prepared according to an internal USDA protocol. A gandy box pulled by a tractor enabled large-scale inoculation, and approximately 6 g of ground barley per meter was applied to the crown of the sugar beets, referred to as the “rosette” inoculation method ^29^.

After the final hyperspectral acquisition 28 days post incoculation, an expert plant pathologist assessed three roots per plot. Individual roots were dug up, cleaned and examined for external lesions, discoloration, tissue softening and internal decay. Destructive assessment was deferred until the final acquisition to preserve plants for repeated spectral measurements and assess accumulated root damage at the end of the experiment. Individual roots were rated from 0 to 7 as described by ^29^ with some modifications: 0 indicated no visible lesions; 1, very small, dry, superficial lesions; 3, blackened epidermis beginning to penetrate into the interior by at least 1 cm; 6, decay affecting 75–100% of the root with decayed centers; and 7, completely dead, shriveled roots. Plot-level disease ratings were calculated as a Disease Index (DI), a weighted average based on the number of plants per 8 disease classes^29^. Each disease rating was multiplied by the number of roots assigned that score, and the resulting values were summed and divided by the total number of roots assessed per plot. For binary classification, scores 0–3 were assigned to the healthy class and scores 4–7 to the unhealthy class (Supplementary Fig. 1). These classes distinguished roots with no or mainly superficial damage from those with more advanced damage. The labels represented final root disease status and were linked to spectral observations from the corresponding plots.

### Hyperspectral data acquisition and preprocessing

Hyperspectral measurements were acquired at the leaf, GC and UAS scales between 8 July and 17 August 2024. Leaf and GC spectra were acquired on five dates each, whereas UAS imagery was acquired over six timepoints: 7 days post inoculation (DPI), or pre inoculation; 0 DPI, the day of inoculation after inoculum was applied; and four more dates following inoculation: 7 DPI, 14 DPI, 21 DPI, and 28 DPI. Counts by acquisition date, scale and final root disease rating are provided in Supplementary Table 2. Leaf and GC spectra were measured using an SVC HR-1024i field spectroradiometer (Spectra Vista Corporation, Poughkeepsie, NY, USA), recording 1,024 channels across 350–2,500 nm. For GC measurements, the foreoptic was positioned approximately 0.7 m above the ground and directed vertically downward, with three measurements collected per plot.

During the same field visit, 4-5 leaves were collected from each plot and measured in the laboratory using a contact Leaf Clip and Reflectance Probe (LC-RP Pro) attached to the same spectroradiometer (Supplementary Table 3).

UAS imagery was acquired at a flight height of 120 m using a HySpex Mjolnir VS-620 system (Norsk Elektro Optikk AS, Norway) operated with HySpex AIR software. The imagery comprised 490 spectral bands spanning 400–2,500 nm. Raw digital measurements were converted to at-sensor radiance through radiometric calibration in HySpex RAD. For georeferencing, raw Global Navigation Satellite System (GNSS) and inertial measurement unit (IMU) data were processed in Applanix POSPac to generate post-processed inertial navigation and event timing data. These outputs were synchronized with the hyperspectral acquisition logs in HySpex NAV to produce navigation files. The radiance images were then orthorectified in PARGE^1^ (Parametric Geocoding; REF4) using these navigation files, the sensor model, boresight parameters and a digital surface model (DSM). PARGE was also used to mosaic individual flight lines and merge visible–near-infrared (VNIR) and shortwave-infrared (SWIR) data. Finally, the orthorectified radiance imagery was atmospherically corrected in DROACOR ^2^ (Drone Atmospheric Correction) to obtain georeferenced surface reflectance for subsequent spectral analysis and feature extraction. Further processing details are provided in^30,31^.

The resulting reflectance cubes were imported into ArcGIS Pro (Esri, Redlands, CA, USA), where plot boundaries were delineated and used to extract imagery for individual plots. Pixels with a normalized difference vegetation index (NDVI) ≤ 0.2 were excluded as background. To obtain a consistent number of spectra from plots containing different numbers of canopy pixels, the retained pixel spectra were grouped using k-means clustering (k = 3), applied separately to each plot and acquisition date. Reflectance was averaged within each cluster to produce three representative spectra per plot and date. Measurements were matched by plot across all three scales within five sampling rounds defined by UAS acquisition dates (8, 15, 22, and 25 July and 5 August 2024). This yielded 1,017 measurements (339 per scale). See Supplementary Table 2 for measurement counts by date and scale.

### Representation-learning framework

We developed a deep learning framework to investigate how disease-related spectral information is represented across three observation scales: Leaf, GC and UAS. This framework was designed to test three competing hypotheses (Figure 1B, Supplementary Table 1): H1 assumes that the underlying disease information is shared across scales; H2 assumes that different observation scales capture different features of disease; H3 assumes that disease information contains both shared and scale-specific spectral information. Based on these assumptions we designed three different deep learning architectures to learn representations of Rhizoctonia root and crown rot (Figure 1C), SR architecture was designed specifically to learn shared spectral features between scales and did not consider scale-specific features; SSR architecture was designed to learn independent scale-specific representations; SSSR was designed learn shared invariant features and private scale-specific features. To ensure architectural consistency, all three strategies were constructed using the same backbone, with differences restricted to the organization, learning constraints and integration of latent representations.

**Figure 1.**
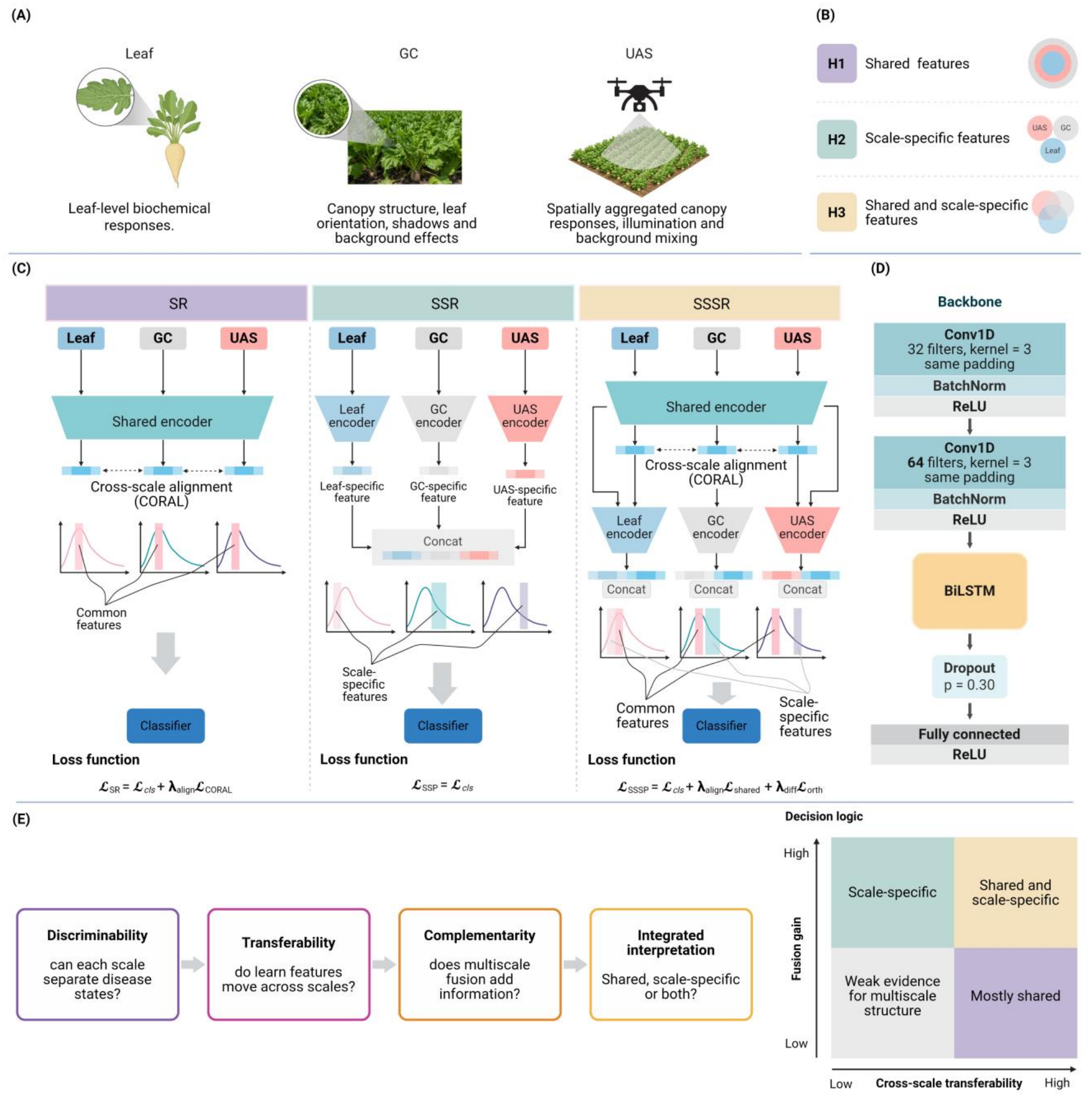
Multiscale representation learning framework for disease classification. (A) Leaf, ground-canopy (GC), and UAS observations represent increasing levels of spatial integration, from leaf-level biochemical responses to canopy structure, illumination effects, background mixing, and field-scale heterogeneity. (B) Three hypotheses were evaluated: shared features across scales (H1), scale-specific features (H2), and combined shared and scale-specific features (H3). (C) These hypotheses were implemented as shared representation (SR) with cross-scale CORAL alignment, scale-specific representation (SSR) with independent encoders, and shared-plus-scale-specific representation (SSSR) with both shared and scale-specific encoders. All models used the same Conv1D-BiLSTM backbone and classifier. (D) Discriminability, transferability, and complementarity analyses were integrated to interpret whether multiscale disease information is mostly shared, scale-specific, or jointly shared and scale-specific.

Backbone uses a modified version of CNN–BiLSTM architecture ^32^ (Figure 1D), which were designed for image classification network, and combined one-dimensional convolutional neural networks (CNN) for spectral feature extraction across several spectral regions with bidirectional long-short term memory for recurrent modelling. This design was motivated by two characteristics of plant–disease spectroscopy. First, plant disease alters multiple physiological and biochemical processes, producing coordinated changes across several spectral regions rather than at a single diagnostic wavelength. Second, disease signatures evolve during infection, and temporally aggregated hyperspectral measurements have been shown to improve early disease discrimination, indicating that the ordering and progression of repeated measurements contain information that is not captured by treating acquisitions independently. Specifically, each plot was represented as a *C* × *T* sequence, where *C* is the number of spectral channels and *T* is the number of acquisition times. The backbone contains two consecutive one-dimensional convolutional blocks. The first convolution uses 32 filters with a kernel size of 3, and the second uses 64 filters with a kernel size of 3; both use same padding and are followed by batch normalization and ReLU activation. The output is passed to a BiLSTM with 128 hidden units, configured to return the final sequence representation, followed by 30% dropout and a fully connected projection to a 64-dimensional latent embedding. To retain the full acquisition sequence for BiLSTM modelling, we did not include temporal pooling between the convolutional and recurrent stages. To control architectural confounding and ensure that differences in performance or learned representations primarily reflect scale and representation strategy rather than model complexity, we used the same CNN–BiLSTM backbone across all multiscale experiments. Accordingly, SR, SSR and SSSR used identical convolutional structures, kernel sizes, numbers of filters and BiLSTM units.

### Shared representation learning (SR)

The SR architecture uses a modified domain-alignment formulation inspired by shared-feature and correlation-alignment approaches^33^. Our SR design assumes that, despite the substantial changes in sensing geometry and signal composition from Leaf to GC to UAS, a component of the disease response is sufficiently conserved to be represented by the same feature extractor and classifier across the scales. We tested this assumption by passing observations from all three scales through a single CNN–BiLSTM encoder with shared weights, rather than fitting a separate encoder for each scale. It should be noted that because shared weights alone do not guarantee that representations from different scales occupy comparable regions of the latent space, we further used correlation alignment (CORAL) as a representation-level constraint. CORAL minimizes differences in the second-order statistics of feature distributions and has been used to reduce domain shifts arising from changes in sensors, environments and acquisition conditions.

Different from implementation of Deep CORAL in Ref^33^, in which CORAL was applied to the activations of the final fully connected classification layer to align a labeled source domain with an unlabeled target domain, our SR formulation applies CORAL directly to the shared latent embeddings before classification. Moreover, rather than defining a single source–target adaptation pair, Leaf, GC and UAS were treated symmetrically as three observation domains. The CORAL loss was calculated for each pair Leaf–GC, Leaf–UAS and GC–UAS and averaged to obtain the overall cross-scale alignment loss (Eq. 2).

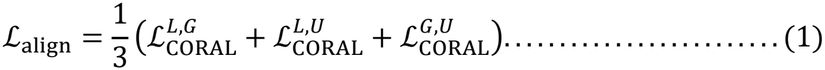

The SR model was optimized jointly for disease discrimination and cross-scale representation alignment, (Eq. 2).

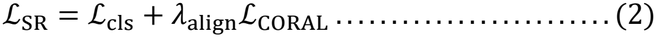

where ℒ_cls_ denotes the disease-classification loss and *λ*_align_controls the contribution of cross-scale alignment. There are two important points to note here. First, SR does not assume that the raw Leaf, GC and UAS spectra are identical; rather, it tests whether their disease-related information can be transformed into a common representation despite scale-dependent differences in the measurements. Second, SR contains no scale-specific or private branch. Thus, information that cannot be accommodated by the common representation is not explicitly retained, making SR a direct test of whether shared disease information alone is sufficient across observation scales.

### Scale-specific representation learning (SSR)

The scale specialization tested in the SSR architecture is implemented by assigning each observation scale its own feature encoder. We focus here on independent encoders because this provides a direct test of whether Leaf, GC and UAS benefit from learning separate representations rather than being constrained to the common latent space used in SR. Each scale used the same CNN–BiLSTM backbone described above, with identical convolutional structure, kernel sizes, filter numbers, BiLSTM units and embedding dimensionality, but with independently learned weights. The resulting Leaf, GC and UAS embeddings were therefore free to adapt to scale-dependent sensing geometry and signal composition. No cross-scale alignment was imposed, and the representations were optimized only for disease classification (Eq. 3).

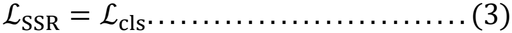

Importantly, SSR does not explicitly separate common and scale-specific information; both may coexist within the same scale-specialized embedding. This makes SSR a controlled test of whether independent scale adaptation alone is sufficient to improve disease representation relative to SR.

### Shared–scale-specific representation learning (SSSR)

The SSSR architecture was designed to test whether disease information is composed of both features conserved across observation scales and features that remain scale dependent. For example, features at the Leaf model that provide valuable leaf biophysical and biochemical properties can be used as complementary inputs to the GC and UAS models. In brief, each Leaf, GC and UAS observation was processed in parallel by a shared encoder and a scale-specific private encoder, using the same CNN–BiLSTM backbone described above. The shared encoder used common weights across the three scales, whereas the private encoders were learned independently for Leaf, GC and UAS. Each branch produced a 128-dimensional embedding, and the shared and private embeddings were concatenated to form a 256-dimensional representation for disease classification. The two branches were constrained to serve different roles. As in SR, CORAL was applied only to the shared embeddings to encourage the disease-related information represented at different scales to occupy a common latent space. We did not align the private embeddings because doing so would suppress the scale-dependent information that these branches were introduced to preserve. However, separate shared and private encoders alone do not guarantee that they learn distinct information. We therefore introduced an orthogonality loss to penalize redundancy between the shared and private representations within each scale. This was defined in Eq. 4.

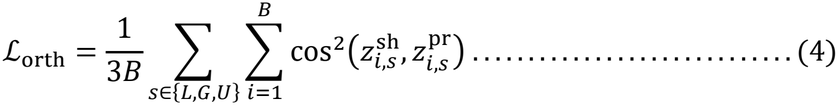

where *B* is the mini-batch size 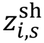 and 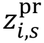 denote the shared and private embeddings of observation *i* at scale *s*, respectively, and cos(. ) is the squared cosine similarity between the two embeddings. Minimizing this term encourages the shared and private representations to approach orthogonal directions in latent space and therefore reduces the information duplicated between the two branches. The use of an explicit nonredundancy constraint is the defining distinction between SSSR and SSR. The complete SSSR objective was defined as (Eq. 5).

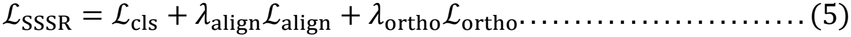

where ℒ_cls_ is the disease-classification loss and ℒ_align_ is the CORAL-based cross-scale alignment loss defined for SR. The coefficients ℒ_align_ and *λ*_ortho_ control the contributions of cross-scale alignment and shared–private separation, respectively. From this formulation, we expect the shared branch to retain disease information that is transferable across Leaf, GC and UAS, whereas the private branches retain complementary information specific to the corresponding observation scale. Thus, SSSR directly tests whether multiscale disease information is better described by an explicit shared–private decomposition than by either a common representation alone or independently specialized representations.

### Model training and implementation

For all model training, Adam optimization was used with a mini-batch size of 32 and an initial learning rate of 1 × 10^-3^. The gradient-decay and squared-gradient-decay factors were set to 0.9 and 0.999, respectively. The learning rate was reduced by a factor of 0.5 every 25 epochs. Training was performed for a maximum of 100 epochs, with the training observations reshuffled at the beginning of each epoch. Validation loss was evaluated during training, and training was stopped if the validation loss did not improve for 12 consecutive epochs; the parameters corresponding to the minimum validation loss were retained. The hyperparameters were selected based on previous studies ^32,34^, with minor adjustments to balance model convergence and training stability. All models were implemented in MATLAB R2026a and trained on a Dell Pro Max Slim FCS1250 workstation running Windows 11 Enterprise, equipped with an Intel Core Ultra 9 285 processor (2.50 GHz), 32 GB RAM and 16 GB graphics memory.

### Evaluation of the representation hypotheses

We evaluated the three representation hypotheses (H1, H2 and H3) through three sequential experiments assessing disease discriminability within scales, information transfer across scales, and complementarity between scales (Figure 1E). The model comparisons and evaluation procedures are summarized in Supplementary Table 4. Hypotheses were evaluated based on the combined evidence from these experiments rather than classification performance alone. Identical data partitions were maintained within each comparison to ensure that observed differences reflected the representations being tested rather than variation in training or test samples.

### Within-scale disease discriminability

We first examined whether disease could be discriminated at each scale and how the representation constraints imposed by SR, SSR and SSSR affected this ability. A CNN–BiLSTM trained independently at each scale served as the unconstrained baseline. For SR, a shared encoder and classifier were trained jointly on leaf, GC and UAS, then evaluated separately at each scale. For SSR, independent encoders and classifiers were trained and evaluated at their respective scales. For SSSR, the same jointly trained model was evaluated using the shared representation (SSSR-shared), scale-specific representation (SSSR; scale-specific part) and their combination (SSSR), each with its corresponding classifier. Thus, the three SSSR outputs were derived from a single trained model rather than separate models. For each scale, we quantified the change in classification accuracy relative to the baseline, using identical held-out samples. Positive and negative values indicated gains and losses in discriminability, respectively. Preservation of baseline performance by SR would be consistent with H1, whereas higher performance under SSR than SR would suggest scale-dependent information consistent with H2. Discriminative contributions from both SSSR-shared and SSSR-scale-specific part, accompanied by improved performance under SSSR, would be consistent with H3. However, within-scale discriminability does not determine whether disease information is shared across scales, as distinct representations may achieve similar classification accuracy. We therefore used cross-scale transferability to assess shared information and multiscale complementarity to determine whether combining observations provides additional disease information.

### Cross-scale transferability

We next tested whether disease information learned at one scale could be transferred to another and whether information organization was better described as shared, scale-specific or shared–private. We first evaluated direct single-source SSR transfer across all pairwise combinations of Leaf, GC and UAS. For each direction (e.g., Leaf – UAS; UAS – Leaf), an SSR model was trained using labeled observations from one source scale and applied directly to a different target scale. Transferability was summarized using the mean F1-score and F1 retention, defined for each repeated split as the cross-scale F1-score divided by the within-target SSR F1-score obtained from the corresponding split. High retention would indicate that disease information learned at one scale remains useful at another, consistent with H1, whereas low retention would indicate stronger scale dependence, consistent with H2. We then tested whether cross-scale performance could be improved by aligning source and target representations. For each source–target pair, SR target-adapted was trained using labeled source observations while unlabeled observations from the target-training partition were passed through the same encoder and aligned with the source representation. Target labels were excluded from training, and performance was evaluated on the target test set (20%). The effect of target adaptation was quantified as the F1-score difference between SR target-adapted and direct SSR transfer for each of the 10 repeated splits, with both models evaluated on identical target test samples. Improvement after alignment would indicate that disease information is shared across scales but is represented differently in their native feature spaces. To test whether a single common representation was sufficient, we next compared SR target-adapted with SSSR shared target-adapted. SSSR jointly learned shared and source scale-specific representations, while only the shared component was aligned with unlabeled target observations and used for target prediction. The F1-score difference between SSSR shared target-adapted and SR target-adapted, calculated for the same 10 data splits, therefore measured the effect of explicitly separating transferable information from scale-specific information. Superior performance under SSSR would support H3, indicating that cross-scale disease information is better represented as a combination of shared and scale-specific components.

Finally, we tested whether information learned from two observed scales could generalize to a third, unseen scale using leave-one-scale-out (LOSO) domain generalization. In turn, Leaf, GC or UAS was withheld as the target, while the remaining two scales were used as labeled sources. We compared four strategies: SSR source ensemble, which combined predictions from independently trained source-specific models; SR pooled, which learned a single representation from pooled source data; SR source-aligned, which additionally aligned the two source representations; and SSSR shared transfer, which learned shared and source-private components and used only the shared representation for prediction on the unseen target. Pairwise F1-score differences across the same 10 repeated splits were used to quantify the effects of source alignment, target adaptation and shared–private decomposition. These analyses distinguished predominantly shared disease information (H1), predominantly scale-specific information (H2) and a mixed shared–private organization (H3).

### Multiscale complementarity

We next examined whether combining observations from different scales improved disease discrimination beyond the best individual scale. We evaluated three pairwise combinations (Leaf+GC, Leaf+UAS and GC+UAS) and one three-scale combination (Leaf+GC+UAS) using SR, SSR and SSSR. Each model was evaluated across the same 10 repeated training–testing splits, with multiscale and single-scale performance compared using the corresponding test observations. For each split, we calculated fusion gain as the difference between the classification accuracy of the combined scales and that of the best individual scale:

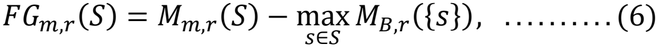

where *M*_*m,r*_(*S*) is the classification accuracy of model *M* using scale combination *S* in split *r*, and *M*_*B,r*_({*s*}) is the accuracy of the single-scale baseline for each scale included in that combination. Positive fusion gain indicated that combining scales improved classification accuracy beyond the best individual scale. Relative fusion gain was calculated by dividing fusion gain by the accuracy of the best individual scale. We further measured the contribution of each scale by comparing classification accuracy before and after adding it to another scale or scale combination. For example, we compared Leaf with Leaf+GC to measure the contribution of GC, and GC with Leaf+GC to measure the contribution of Leaf. We also compared each pairwise combination with Leaf+GC+UAS to measure the contribution of the third scale. For the three-scale combination, we additionally evaluated the change in accuracy when Leaf, GC or UAS was removed individually. All comparisons were made within the same 10 training–testing splits. To examine how shared and scale-specific information contributed to multiscale performance, we evaluated SSSR-shared, SSSR; scale-specific part and SSSR for each scale combination. The additional contribution of scale-specific information was calculated as the accuracy difference between SSSR and SSSR-shared, whereas the additional contribution of shared information was calculated as the difference between SSSR and SSSR scale-specific part:

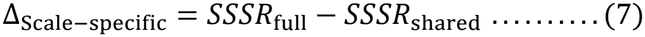

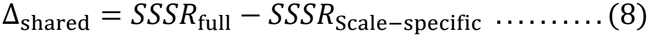

Positive differences indicated that combining both representations improved classification accuracy compared with either component alone.

### Representation-level evaluation of shared and scale-specific disease information

We further examined whether the learned representations retained disease information across scales, preserved information about observation scales and captured similar disease-related changes. After training SR, SSR and SSSR across the 10 repeated training–testing splits, we fixed the encoder weights and extracted representations from the training and test observations at Leaf, GC and UAS. SR produced a shared representation, SSR produced independent scale-specific representations, and SSSR produced both shared and private representations. We first assessed whether representations learned at one scale could distinguish healthy from unhealthy observations at another. For each representation, a support vector machine (SVM) classifier was trained using the representations and disease labels from one scale and tested separately at Leaf, GC and UAS. Features were standardized using the training-scale mean and standard deviation, with the same parameters applied to all test scales. Neither the encoder nor the SVM was updated using data from the test scales. This procedure was repeated with each scale serving as the training source and evaluated separately for SR, SSR, SSSR-shared and SSSR; scale-specific part. Performance was measured using accuracy, F1-score, balanced accuracy and area under the receiver operating characteristic curve (AUC), with accuracy reported in the representation-transfer matrix. We next examined whether each representation retained information that distinguished the three observation scales. For each model, training representations from Leaf, GC and UAS were combined, and an SVM classifier was trained to predict their scale labels. The classifier was evaluated on the combined held-out representations, with accuracy, F1-score and balanced accuracy averaged across the 10 splits. Higher accuracy indicated greater separation between scales, whereas lower accuracy indicated less information about scale identity.

To visualize differences between scales, we combined the held-out representations and projected them into two dimensions using uniform manifold approximation and projection (UMAP). Separate projections were generated for SR, SSR, SSSR-shared and SSSR; scale-specific part. UMAP was used only for visualization; all quantitative comparisons were performed using the original representations. Finally, we examined whether disease produced similar changes in the learned representations across scales. For each scale (s), we calculated a disease-direction vector as the difference between the mean unhealthy and healthy representations (Eq. 9).

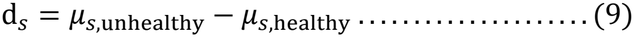

Where *μ*_*s*,unhealthy_ and *μ*_*s*,healthy_ are the mean embeddings of unhealthy and healthy held-out observations, respectively. Directional agreement between two scales *s* and *t* was then calculated using cosine similarity (Eq. 10).

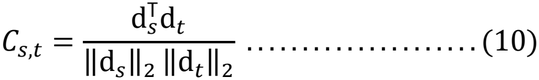

Values of +1, 0 and −1 indicated the same direction, no directional agreement and opposite directions, respectively. We calculated similarity for Leaf–GC, Leaf–UAS and GC–UAS using SR, SSSR-shared and SSSR; scale-specific part. SSR was excluded because its independently trained encoders produced representations in different coordinate systems, preventing direct comparison of disease directions. All similarities were calculated using the original representations rather than the UMAP projections. These analyses provided further tests of the three hypotheses. H1 would be supported by preserved cross-scale disease discrimination, reduced scale identity and similar disease directions under SR. H2 would be supported by stronger scale identity and weaker cross-scale discrimination under SSR. H3 would be supported if SSSR-shared retained greater cross-scale consistency while SSSR-scale-specific part preserved stronger scale-dependent information.

### Integrated hypothesis evaluation

We evaluated the three hypotheses by combining results from within-scale discriminability, cross-scale transferability and multiscale complementarity. H1 would be supported if SR maintained classification accuracy close to the single-scale baseline, cross-scale transferability was high, and multiscale fusion and private representations provided little additional improvement. H2 would be supported if SSR outperformed SR within scales, cross-scale transferability was low, and combining scales improved classification beyond the best individual scale. H3 would be supported if both SSSR-shared and SSSR; scale-specific part retained disease discrimination, shared information transferred across scales, and SSSR improved classification beyond either component alone, particularly when multiple scales were combined. Thus, the three hypotheses were assessed using the combined results of all three experiments rather than any single classification measure.

## Results

### Disease discriminability is retained across scales but varies with representation strategy

Disease discrimination varied across observation scales, with consistently higher accuracies at UAS and leaf scales than at GC (Figure 2a). All representation strategies retained substantial discriminative information, although their relative performance differed across scales (Figure 2b). At the leaf scale, SR showed the largest median improvement over the baseline, whereas SSR and the SSSR variants generally produced comparable or slightly lower accuracies. At GC, differences between representations were small, with median accuracy changes near or below the baseline (CNN-BiLSTM) and greater variability under SR. At UAS, SSR and SSSR-scale-specific part showed the largest median gains, while SSSR-shared generally performed below the baseline. Combining shared and private representations in SSSR improved accuracy relative to SSSR-shared but did not consistently outperform SSSR-scale-specific part. Analysis across eight classification metrics further supported the scale-dependent effects of representation learning, with improvements under SR at the leaf scale and under SSR and SSSR-scale-specific part at UAS, but more variable responses at GC (Supplementary Fig. 3). These findings indicate that disease information was retained under both shared and scale-specific representations, but their relative contributions depended on observation scale. Whether these differences reflect shared or complementary disease information was subsequently examined through cross-scale transferability and multiscale complementarity.

**Figure 2.**
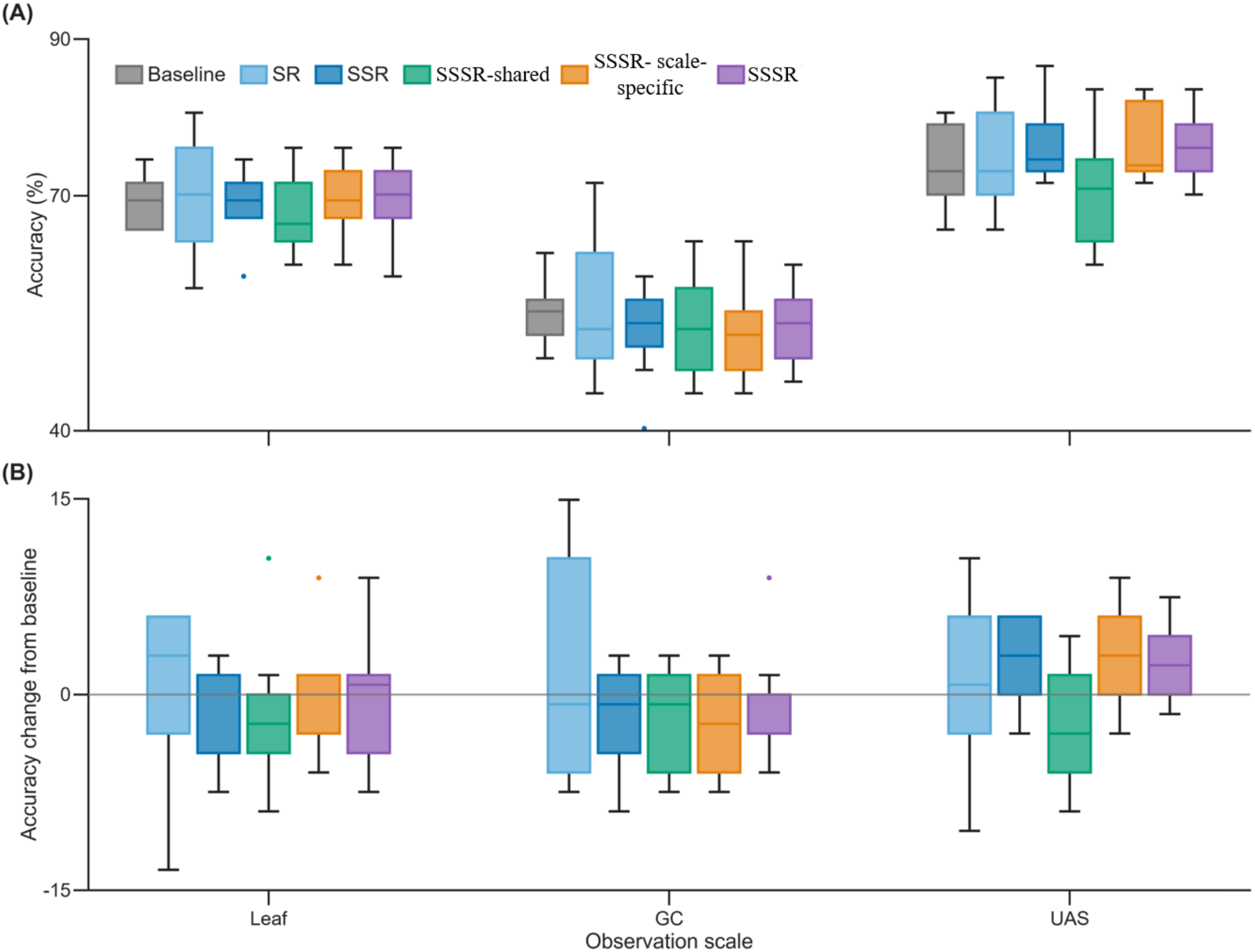
Within-scale disease discriminability across representation-learning strategies. (A), Classification accuracy for the single-scale CNN–BiLSTM baseline, shared representation (SR), scale-specific representation (SSR), and shared– scale-specific representation (SSSR) evaluated using shared (SSSR-shared), private (SSSR-scale-specific part) and combined (SSSR) embeddings at leaf, ground-canopy (GC) and uncrewed aerial system (UAS) scales. (B), Corresponding changes in accuracy relative to the single-scale baseline (Δ Accuracy = Accuracy of representation – Accuracy of baseline, in percentage points). The horizontal line indicates no change from baseline. Box plots show the median, interquartile range and whiskers, with outliers plotted individually.

### Cross-scale transfer reveals transferable and scale-dependent disease information

Direct single-source SSR transfer showed that disease information was only partly transferable between observation scales and that transfer depended strongly on direction (Figure 3a). Relative to within-target SSR performance, Leaf retained 69.7% of GC performance and 63.0% of UAS performance, whereas GC retained 61.2% of Leaf performance and 63.0% of UAS performance. Transfer in the opposite direction was substantially weaker: UAS retained only 9.1% of Leaf performance and 23.1% of GC performance. Thus, information learned at one scale remained useful at another, but the substantial and asymmetric losses in F1-score indicate that cross-scale disease information was not fully transferable. We next tested whether these transfer losses could be reduced by aligning the source and target representations. Target-adapted SR improved F1-score in most transfer directions relative to direct SSR transfer (Figure 3b), with the largest gains approaching 20 F1 points. The improvement varied among source–target pairs, and UAS to Leaf showed little or no benefit. These results indicate that representation alignment recovered part of the information lost during direct transfer, although the extent of recovery depended on the scales being connected.

**Figure 3.**
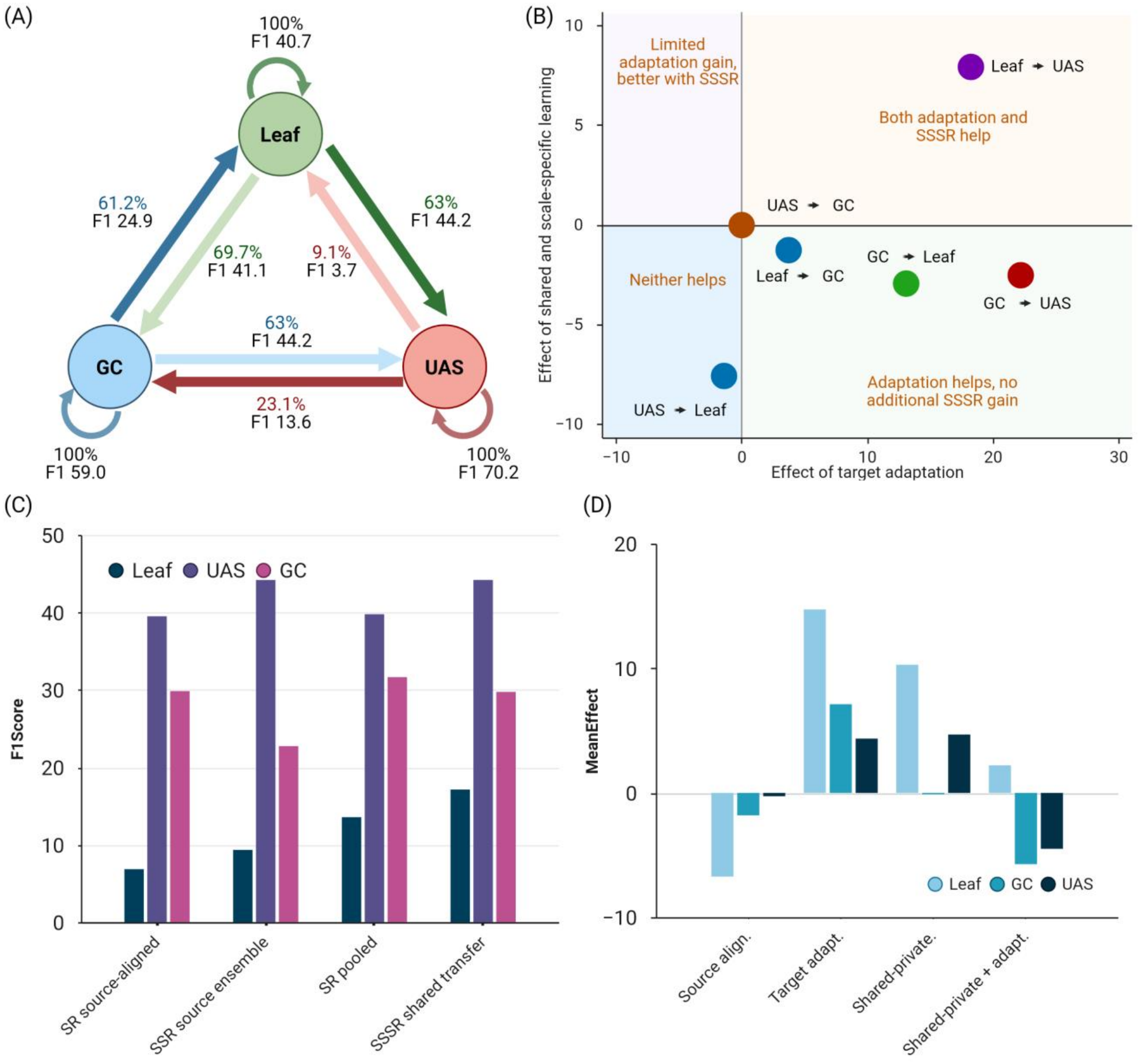
Cross-scale transfer and generalization of disease information. (A), Direct transfer of SSR models between Leaf, GC and UAS. Arrows show the source-to-target direction; values indicate mean F1-score and the percentage of within-target SSR performance retained after transfer. Self-loops show within-scale SSR performance. (B), Change in F1-score after target adaptation with SR (x axis) and the additional change after shared–private learning with SSSR (y axis) for each transfer direction. (C), Leave-one-scale-out performance when one scale was excluded from labeled training and the remaining two were used as sources. Bars show mean F1-score for the four tested strategies. d, Mean change in F1-score associated with source alignment, target adaptation and shared–private learning for each held-out scale. Positive values indicate improved performance, and negative values indicate reduced performance.

We then asked whether separating shared and scale-specific information provided additional benefit beyond target adaptation. Compared with target-adapted SR, SSSR shared target-adapted produced a marked additional gain for Leaf to UAS, whereas effects for most other transfer directions were small or negative (Figure 3b). Thus, shared–private decomposition did not consistently improve pairwise transfer once source and target representations had already been aligned. In the pairwise setting, target adaptation accounted for most of the recoverable improvement, with additional benefit from shared–private learning limited to specific scale combinations. We next tested whether information learned jointly from two scales could generalize to a third scale that was excluded from labeled training (Figure 3c). When Leaf was held out, SSSR shared transfer achieved the highest mean F1-score (∼17%), compared with ∼14% for SR pooled, ∼9% for the SSR source ensemble and ∼7% for SR source-aligned. When GC was held out, SR pooled performed best (∼32%), followed by SR source-aligned and SSSR shared transfer (∼30%) and the SSR source ensemble (∼23%). When UAS was held out, the SSR source ensemble and SSSR shared transfer both achieved ∼44% F1, compared with ∼40% for SR pooled and SR source-aligned. Thus, the benefit of multi-source learning depended on the unseen target scale rather than on a single representation strategy performing best in all cases.

The LOSO effect analysis clarified these differences (Figure 3d). Aligning the two source scales alone did not improve generalization, with effects near zero or negative for all three held-out targets. By contrast, adding unlabeled target observations to the alignment step improved performance, with the largest gain for held-out Leaf (∼15 F1 points). Shared–private decomposition without target adaptation also improved generalization most clearly for held-out Leaf (∼10 points) and UAS (∼5 points) but had little effect for GC. Once target adaptation was included, however, adding shared–private decomposition provided little further improvement and reduced performance for GC and UAS. These results show that disease information was partly transferable but strongly scale dependent. Direct transfer preserved a substantial fraction of performance for some scale pairs but failed for others; target adaptation recovered additional information in several directions; and shared–private learning provided selective benefits, particularly when generalizing to an unseen scale without target adaptation. This pattern is most consistent with H3.

### Multiscale fusion reveals complementary disease information across observation scales

Multiscale fusion gains varied across scale combinations and representation strategies (Figure 4a). SSR and SSSR generally improved disease detection performance for any scale combinations that include UAS, whereas SR produced negative fusion gains, indicating that forcing observations into a common representation reduced the benefit of combining scales. In contrast, Leaf+GC showed limited or negative gains across all three strategies, suggesting little additional information beyond the best individual scale. We next examined the contribution of each scale using SSSR (Figure 4b). UAS provided the largest improvement, increasing F1-score by approximately 21 percentage points when added to Leaf, 16 points when added to GC and 17 points when added to Leaf+GC. Adding GC to Leaf provided a smaller gain (∼4 points), whereas adding Leaf to GC reduced performance. Thus, the contribution of each scale depended on the scales already included, with UAS providing the greatest additional disease information. Finally, we examined whether fusion gains arose from shared or scale-specific representations (Figure 4c). The scale-specific component contributed approximately 8–9 F1 percentage points for Leaf+UAS, 23 points for GC+UAS and 20 points for Leaf+GC+UAS, with significant differences for all three combinations. In contrast, the shared component contributed little additional improvement, and neither component showed a significant contribution for Leaf+GC. These findings indicate that multiscale fusion gains were driven primarily by scale-specific information, particularly from UAS, rather than additional information from the shared representation.

**Figure 4.**
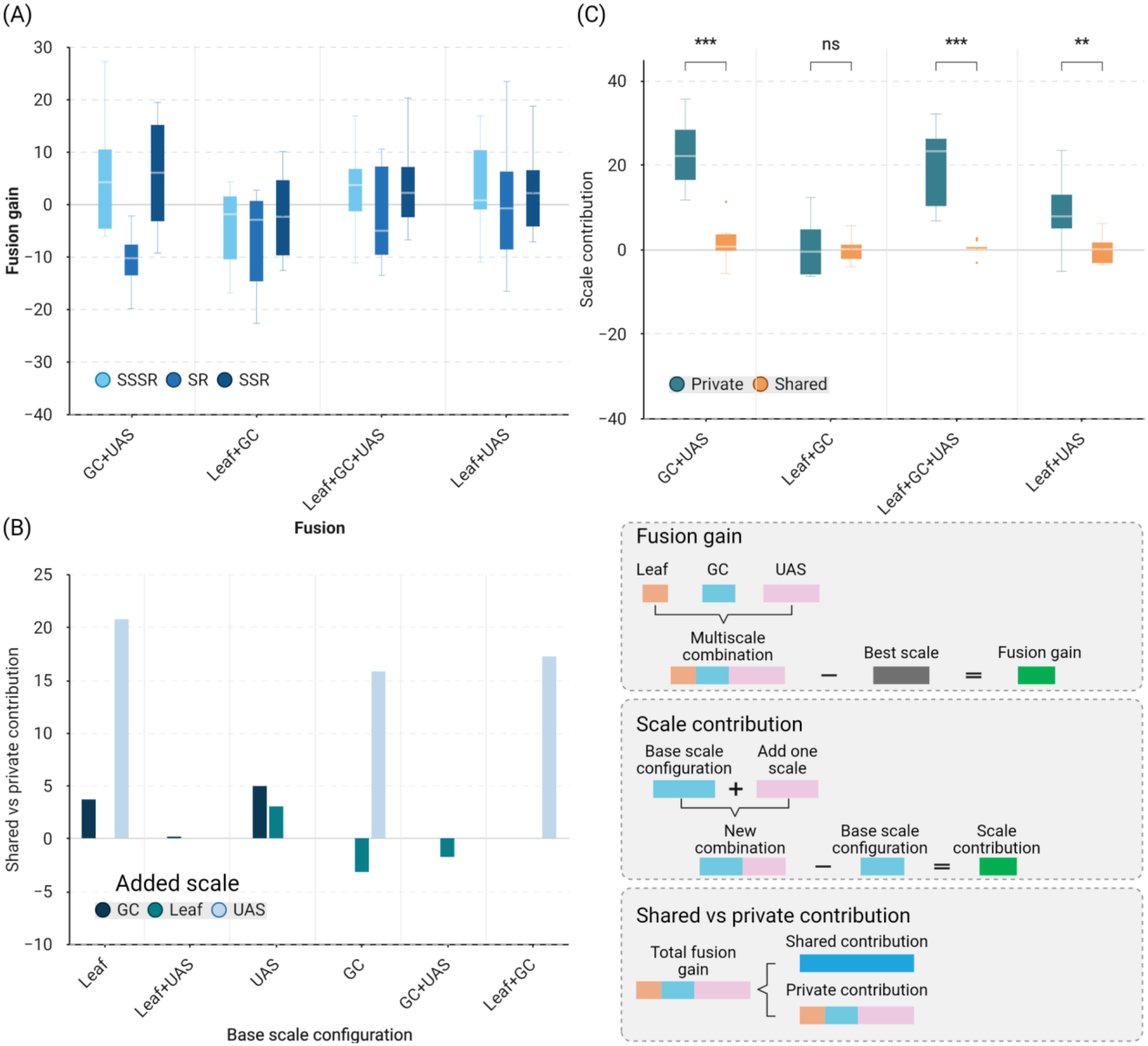
Multiscale fusion reveals complementary and scale-specific disease information. (A), Fusion gains across scale combinations under SR, SSR and SSSR, measured relative to the best-performing individual scale included in each combination. (B), Additional contribution of each scale under SSSR, measured as the change in F1-score when adding that scale to another scale or scale combination. (C), Contributions of shared and private representations under SSSR, measured as the difference in F1-score between SSSR and SSSR-scale-specific part or SSSR-shared, respectively. Positive values indicate improved classification performance. The schematic illustrates the three analyses: fusion gain, individual-scale contribution and shared–private contribution. Significance annotations indicate differences between shared and private contributions (ns, not significant; *P* < 0.01; *P* < 0.001).

### Representation-level evidence of shared and scale-specific disease information

Representation-level analysis showed that disease information remained partly transferable across scales, although the learned representations differed in how strongly they preserved scale identity (Fig. 5). SR and SSSR-shared maintained cross-scale classification accuracies of 0.52–0.72 and 0.54– 0.72, respectively, whereas SSR and SSSR-scale-specific part showed greater variation across transfer directions (Fig. 5a). Scale classification accuracy reached 100% for SSR and SSSR-scale-specific part, compared with 77.0% for SR and 75.2% for SSSR-shared (Fig. 5b), indicating that private representations retained more information about scale. Consistently, UMAP showed clearer separation of Leaf, GC and UAS under SSR and SSSR-scale-specific, whereas SR and SSSR-shared showed greater overlap (Fig. 5c). Disease-direction similarity varied across scale pairs (Fig. 5d). Leaf–UAS showed the strongest agreement under SR (0.80) and SSSR-shared (0.77), whereas Leaf–GC and GC–UAS showed weak or negative agreement. SSSR-scale-specific part showed weak positive agreement across all pairs (0.24–0.39). These results indicate that shared representations reduced, but did not eliminate, differences between scales, and that consistency in disease-related changes depended on the scale pair.

**Figure 5.**
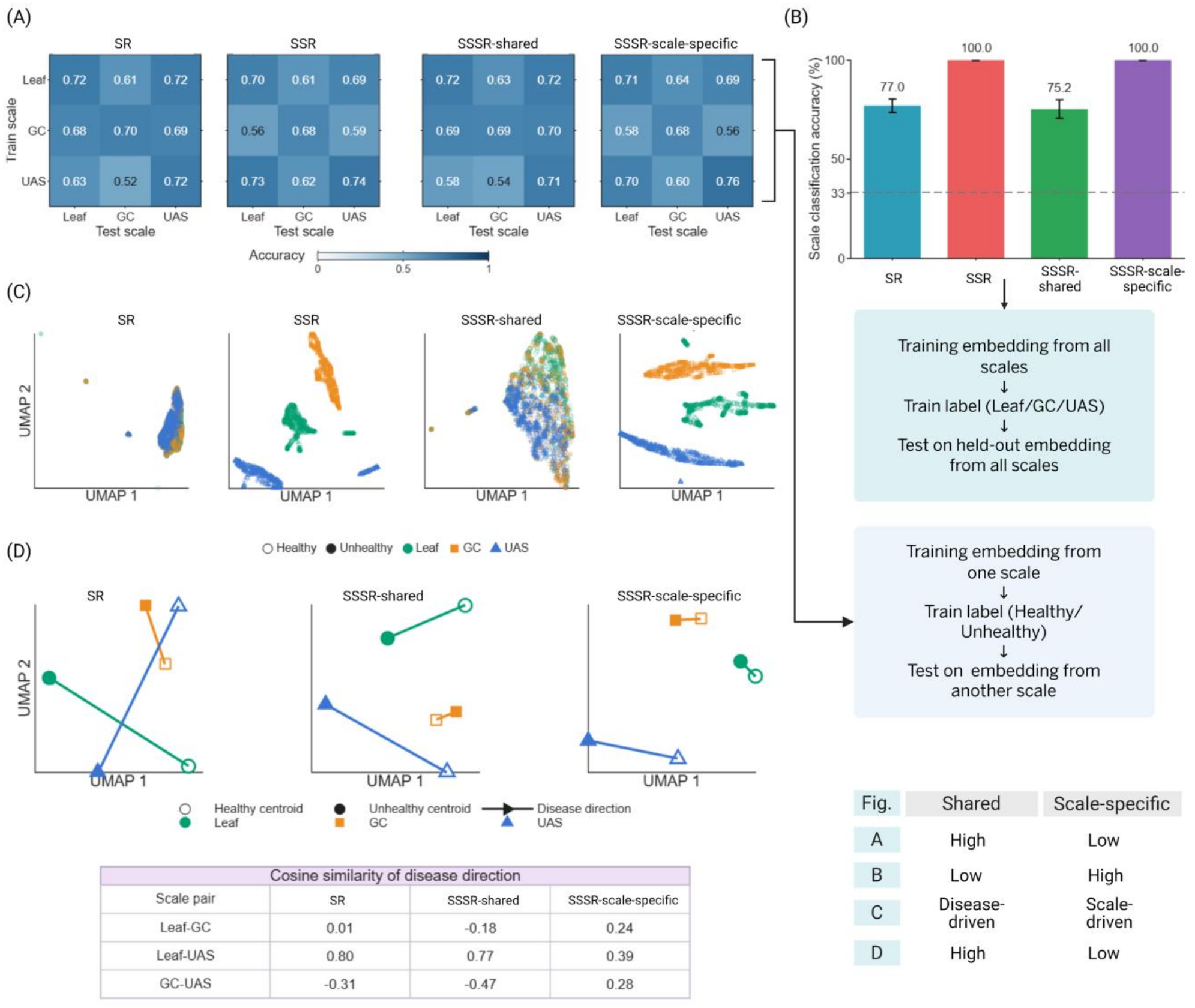
Shared and scale-specific representations differ in disease transferability and scale identity. A, Cross-scale disease classification accuracy using an SVM trained on representations from one scale and tested on each scale. Rows indicate training scales and columns indicate test scales. B, Accuracy of predicting observation scale (Leaf, GC or UAS) from each representation, with the dashed line indicating 33.3% chance accuracy. C, UMAP projections of held-out representations, coloured by observation scale. d, Disease-direction vectors between healthy and unhealthy group means, illustrated in two dimensions, with cosine similarities calculated from the original representations for each scale pair. Results are based on 10 repeated training–testing splits.

## Discussions

Understanding how disease information is distributed across sensing scales is essential for developing transferable AI models and determining when multiscale observations should be combined. In this study, we developed representation-learning strategies to test three hypotheses: predominantly shared information (H1), predominantly scale-specific information (H2), and a combination of shared and scale-specific information (H3). Using a common backbone, we compared how these strategies affected disease discrimination, transfer between scales and the benefit of combining scales. Our objective was to understand which information should be retained when designing models for multiscale disease detection.

Previous cross-scale learning studies have addressed differences in spatial resolution, viewing geometry, illumination and background by encouraging common disease representations. For example, Mohanty et al. ^18^ used fine-tuning to improve leaf-to-UAV transfer and supervised contrastive learning to align features from the same disease class across scales. Similarly, Patil et al. ^35^ evaluated maximum mean discrepancy and contrastive learning with MobileNetV3 and EfficientNet-B0 to reduce differences between leaf and UAV representations. These approaches demonstrate the value of feature alignment for cross-scale prediction. However, improved transfer does not prove whether retaining additional scale-dependent information could further improve disease detection.

This possibility of improving disease detection using multiscale hyperspectral sensing is supported by previous observations that disease-sensitive spectral responses can persist across scales while changing in strength or expression ^13,15^. Such findings suggest that shared disease responses may coexist with information that is more apparent at a more refined or larger scale. Encouraging a common representation could suppress these complementary responses. Conversely, training separate models at each scale ^15,36^ allows scale-dependent information to be retained, but the resulting disease representations may still contain shared information. Therefore, our hypothesis-driven comparison examined when a common representation is sufficient, when separate representations are beneficial and when both should be retained. These distinctions can inform the interpretation of hyperspectral disease signatures and the design of practical crop disease monitoring systems.

We first evaluated disease classification within each sensing scale to establish a baseline for interpreting cross-scale transfer and fusion (Figure 2). All three scales contained useful disease information, with UAS providing stronger discrimination than Leaf and GC. This pattern is consistent with the biology of RRCR, in which crown and root damage can lead to wilting, canopy decline and plant death. UAS observations summarize canopy condition over a larger area and may therefore better represent the plot-level consequences of patchy disease development and mixed disease response than localized Leaf and GC measurements. This interpretation is consistent with previous work using UAV imagery to assess RRCR at both plant and plot levels ^28^. The effects of representation learning also differed among scales. SR benefited Leaf most clearly, whereas UAS benefited more from SSR and SSSR-scale-specific part. These results suggest that useful leaf-level disease responses could be retained in a common representation, while UAS classification benefited from retaining scale-dependent features. However, these performance differences alone do not show whether the information retained was shared across scales or complementary.

To assess whether disease information was shared across scales, we examined directional cross-scale transfer (Figure 3a). Leaf and GC models retained useful discrimination in UAS observations, whereas UAS models transferred poorly in the reverse directions (H1). Leaf-level physiological and biochemical responses may remain detectable in GC and UAS spectra, although modified by canopy structure, background mixing and atmospheric effects. Conversely, UAS observations integrate additional structural and spatial disease manifestations that may not be captured at finer scales, potentially explaining this asymmetry. Partial transferability supports H1, whereas substantial transfer losses support H2. We then used target adaptation to examine whether differences in representation explained part of the transfer loss (Figure 3b). Improvements for Leaf-to-UAS and GC-to-UAS suggest that alignment recovered access to shared disease responses (H1). Notably, SSSR provided an additional benefit for Leaf-to-UAS, indicating that separating scale-specific variation can help the shared branch retain transferable information. However, neither approach improved reverse transfer from UAS, leaving differences in disease cues and acquisition conditions as possible explanations (H2). Furthermore, including unlabeled target observations improved transfer beyond aligning the two source scales alone (Figure 3c,d). This suggests that a common representation learned from observed scales may not fully accommodate disease responses at another scale. These findings are consistent with assuming that scales may contain both common and scale-dependent information (H3).

Our multiscale fusion analysis provided further evidence that scales contain complementary disease information (Figure 4). The benefit of GC–UAS fusion under SSR and SSSR suggests that GC contributed useful information beyond that captured by UAS alone, despite its weaker within-scale discrimination. The greater contribution of SSSR-scale-specific part than SSSR-shared further suggests that this additional value was better retained when models preserved differences between scales. However, the limited benefit of Leaf–GC fusion indicates Leaf and GC may capture overlapping disease information because both are point-based measurements. Together with directional transfer from Leaf and GC to UAS, these findings support H3: shared disease information can support cross-scale prediction, while scale-dependent information can provide additional discrimination through fusion. Thus, successful transfer does not remove the need to preserve differences between scales, and strong performance at one scale does not make other scales redundant. Representation learning should retain transferable disease responses while preserving features that add predictive value when scales are combined.

For plant disease monitoring, these findings favor selecting measurements according to the intended decision. A model intended for transfer between sensing platforms should be tested in the actual deployment direction, successful Leaf-to-UAS transfer does not guarantee successful UAS-to-Leaf transfer. Multiscale systems should preserve features that add information beyond existing measurements. In our experiment, the limited benefit of Leaf+GC and the larger contribution of UAS suggest that repeated sampling at nearby scales may be less useful than combining observations with demonstrated complementarity like UAS. Leaf and GC may capture redundant information, whereas UAS provides complementary structural and spatial information.

Our study was limited to RRCR in sugar beet, and the observed relationships may differ among diseases, crops and sensing conditions. Differences in sensor characteristics and observation geometry may also contribute to the apparent scale dependence of disease information. Further evaluation across additional crop–disease systems, acquisition conditions and independent datasets is needed to establish how broadly these findings apply. Linking the learned representations to measured physiological traits, canopy structure and disease severity would also help explain the biological sources of shared and complementary information.

## Conclusions

This study demonstrates that hyperspectral observations of plant disease contain both shared and scale-specific information across Leaf, GC and UAS scales. Disease information was partly transferable across scales, but combining observations improved classification primarily through scale-specific information, particularly from UAS. These findings suggest that no single representation strategy fully captures the information available across observation scales. For multiscale plant disease phenotyping, our results highlight the importance of distinguishing disease responses that remain detectable across scales from those that emerge through differences in and spatial variation, soil background, and atmospheric effects. This distinction may also be relevant to phenotyping other biotic and abiotic stresses, where physiological and structural responses can vary with observation scale, although its broader applicability requires further testing. By identifying when information can be transferred between scales and when combining scales provides additional value, this framework offers a basis for designing multiscale phenotyping approaches that preserve complementary information while supporting transfer across sensing platforms.

## Acknowledgement

This work was supported by USDA-ARS Appropriated Project Numbers 010528-00002 and 58-3012-4-021. The USDA is an equal opportunity provider and employer. Mention of trade names or commercial products in this publication does not imply recommendation or endorsement by the USDA. The project was also supported by Dr. Phuong D. Dao’s startup fund provided by The University of Texas at Austin. The Western Sugar Joint Research Committee and the Beet Sugar Development Foundation contributed partial funding for this project.

## Author contribution

**Alwaseela Abdalla**: Writing original draft, software, methodology, data curation, conceptualization, and visualization, final manuscript preparation. **Yuwei Yin**: Data curation & processing, writing part of the original draft, review & editing. **Olivia E. Todd**: Experimental design, data acquisition, writing part of the draft, review & editing. **Kevin M. Dorn**: Funding acquisition, investigation, review & editing. **Phuong D. Dao**: Project administration, funding acquisition, investigation, conceptualization, supervision, review & editing.

## Footnotes

1 Parge - Rese Remote Sensing Software

2 https://www.rese-apps.com/droacor/

## Notes

### Competing Interest Statement

The authors have declared no competing interest.

