## Supplementary Information for "Disease information across scales informs sensing system and deep learning model design for hyperspectral detection of plant diseases"


**Supplementary Table 1** | Scientific hypotheses evaluated in this study and their implications for multiscale hyperspectral disease representation.

| Hypothesis | Scientific premise | Biological expectation | Model prediction | Representation-learning strategy | Evidence supporting the hypothesis |
| --- | --- | --- | --- | --- | --- |
| H1. Shared Representation (SR) | Observation scale changes how disease is observed but not the underlying disease information. | The same physiological disease process is expressed across leaf, canopy, and UAV observations; differences arise primarily from spatial aggregation and observation geometry. | Features from different scales should be transferable and align naturally into a common representation. | Learn a shared scale-invariant representation using cross-scale alignment. | • High cross-scale transfer accuracy<br>• Alignment improves performance<br>• Small benefit from multiscale fusion<br>• High similarity of learned representations across scales |
| H2. Scale-Specific Representation (SSR) | Different observation scales capture different manifestations of disease. | Leaf observations emphasize biochemical and physiological responses; canopy observations emphasize structural responses; UAV observations capture spatial organization and disease spread. | Representations from different scales should remain distinct and combining them should outperform any single representation. | Learn independent scale-specific representations followed by late fusion | • Poor cross-scale transfer<br>• Large improvement from multiscale fusion<br>• Alignment provides little benefit or decreases performance<br>• Low representation similarity across scales |
| H3. Shared–Private Representation (SPR) | Disease information contains both common and scale-specific components. | All observation scales share core disease characteristics while also capturing unique biological information associated with their spatial support. | Both alignment and scale-specific learning contribute to improved performance. | Jointly learn shared invariant features and private scale-specific features before fusion. | • Moderate cross-scale transfer<br>• Moderate fusion improvement<br>• Shared–private model achieves the best overall performance<br>• Shared embeddings overlap while private embeddings remain distinct |

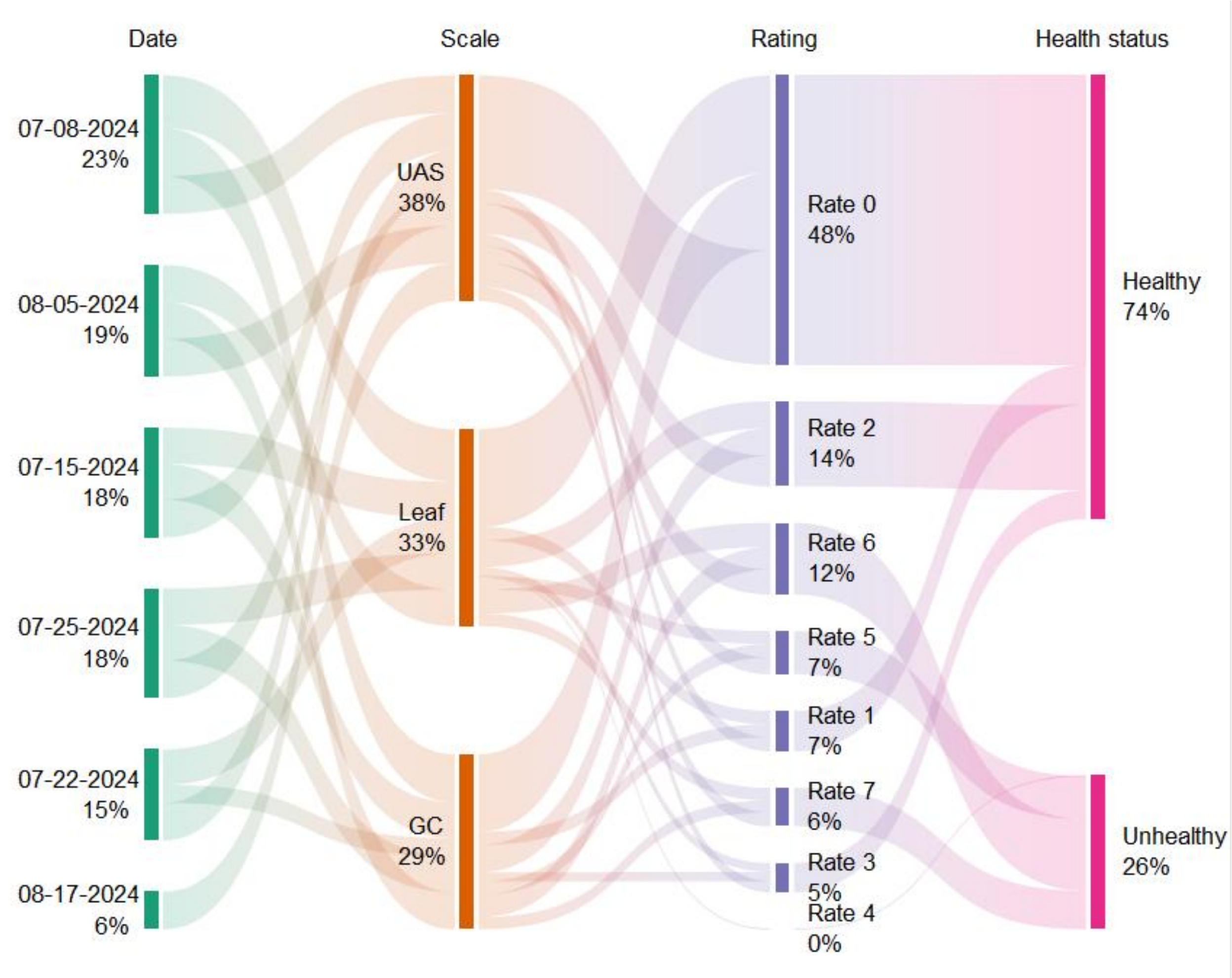


**Supplementary Fig. 1 |** Distribution of disease severity and health status across sensing dates and scales. Alluvial diagram showing the distribution of samples collected at the leaf, ground-canopy (GC), and unmanned aerial system (UAS) scales across six dates. Disease severity was rated from 0 to 7, with ratings 0 – 3 classified as Healthy and ratings 4 – 7 as Unhealthy. The width of each node and connecting flow is proportional to the number of samples, and percentages indicate the proportion of total observations in each category.

**Supplementary Table 2 | Hyperspectral observations by acquisition date, scale and root disease rating.** Disease severity was rated on a scale from 0 to 7, with ratings 0–3 classified as Healthy and ratings 4–7 as Unhealthy. Measurements were collected at the leaf, ground-canopy (GC), and unmanned aerial system (UAS) scales. Dashes indicate unavailable measurements.

| Date | Scale | Rating | | | | | | | | Healthy (0 – 3) | Unhealthy (4 – 7) | Total |
|---|---|---|---|---|---|---|---|---|---|---|---|---|
| | | 0 | 1 | 2 | 3 | 4 | 5 | 6 | 7 | | | |
| 07-08-2024 | Leaf | 55 | 9 | 16 | 5 | 1 | 4 | 16 | 7 | 85 | 28 | 113 |
| | GC | 50 | 9 | 16 | 5 | — | 5 | 12 | 7 | 80 | 24 | 104 |
| | UAS | 41 | 5 | 11 | 4 | — | 6 | 9 | 5 | 61 | 20 | 81 |
| 07-15-2024 | Leaf | 37 | 5 | 10 | 4 | — | 6 | 11 | 5 | 56 | 22 | 78 |
| | GC | 40 | 4 | 10 | 3 | — | 6 | 9 | 5 | 57 | 20 | 77 |
| | UAS | 41 | 5 | 11 | 4 | — | 6 | 9 | 5 | 61 | 20 | 81 |
| 07-22-2024 | Leaf | 39 | 5 | 10 | 3 | — | 6 | 8 | 5 | 57 | 19 | 76 |
| | GC | 0 | 5 | 11 | 4 | — | 6 | 9 | 4 | 20 | 19 | 39 |
| | UAS | 41 | 5 | 11 | 4 | — | 6 | 9 | 5 | 61 | 20 | 81 |
| 07-25-2024 | Leaf | 40 | 5 | 11 | 3 | — | 6 | 8 | 5 | 59 | 19 | 78 |
| | GC | 37 | 5 | 11 | 4 | — | 6 | 9 | 5 | 57 | 20 | 77 |
| | UAS | 41 | 5 | 11 | 4 | — | 6 | 9 | 5 | 61 | 20 | 81 |
| 08-05-2024 | Leaf | 39 | 5 | 11 | 4 | — | 6 | 9 | 5 | 59 | 20 | 79 |
| | GC | 40 | 5 | 11 | 4 | — | 6 | 9 | 5 | 60 | 20 | 80 |
| | UAS | 41 | 5 | 11 | 4 | — | 6 | 9 | 5 | 61 | 20 | 81 |
| 08-17-2024 | Leaf | — | — | — | — | — | — | — | — | — | — | — |
| | GC | — | — | — | — | — | — | — | — | — | — | — |
| | UAS | 41 | 5 | 11 | 4 | 0 | 6 | 9 | 5 | 61 | 20 | 81 |

**Supplementary Table 3 |** Characteristics of hyperspectral observations and data acquisition at Leaf, GC, and UAS scales.

| Observation scale | Leaf | GC | UAS |
|---|---|---|---|
| Primary disease manifestation | Physiological and biochemical changes | Structural changes and canopy degradation | Spatial distribution and disease patterns |
| Sensor | SVC HR-1024i | SVC HR-1024i | HySpex Mjolnir VS-620 system |
| Platform | Handheld | Handheld | UAS |
| Experimental plots | Same plots | Same plots | Same plots |
| Acquisition dates | Same dates | Same dates | Same dates |
| Sensor calibration | Same protocol | Same protocol | Independent UAV calibration |
| Observation distance | Contact | 0.3 – 0.4 m | 120 m |
| Spectral range | 350–2,500 nm | 350–2,500 nm | 400–2,500 nm |
| Spectral sampling | 1,024 bands | 1,024 bands | 00 bands |
| Spatial support | Single leaf | Multiple leaves / ground canopy | Entire field canopy |

**Supplementary Table 4** | Model comparisons and analytical procedures for evaluating multiscale disease representations.

| Evaluation | Model comparison | Evaluation procedure |
| --- | --- | --- |
| Discriminability | Baseline vs. SR, SSR and SSSR | Evaluate disease discrimination within each observation scale. |
| | SR vs. SSR | Evaluate shared and independently learned representations. |
| | SSSR-shared vs. SSSR-scale-specific vs. full SSSR | Evaluate the discriminative ability of individual and combined representation components. |
| Transferability | Within-scale SSR vs. cross-scale SSR | Train at one scale and test at another across all six transfer directions. |
| | Direct SSR transfer vs. SR target-adapted | Assess the effect of aligning labeled source and unlabeled target representations. |
| | SR target-adapted vs. SSSR-shared target-adapted | Assess the effect of separating shared and scale-specific information during target adaptation. |
| | SSR source ensemble vs. SR pooled vs. SR source-aligned vs. SSSR-shared transfer | Train using two source scales and evaluate on the third, unseen scale. |
| Complementarity | Multiscale SR, SSR and SSSR vs. best single-scale baseline | Evaluate all pairwise and three-scale combinations. |
| | Scale combinations with vs. without an individual scale | Quantify the additional contribution of each observation scale. |
| | Full SSSR vs. SSSR-shared and SSSR-scale-specific | Quantify the additional contribution of each representation component. |
| Representation-level evaluation | SR, SSR, SSSR-shared and SSSR-scale-specific | Train an SVM on fixed embeddings from one scale and test across all scales. |
| | SR, SSR, SSSR-shared and SSSR-scale-specific | Train an SVM to predict observation-scale identity. |
| | SR, SSR, SSSR-shared and SSSR-scale-specific | Visualize representation overlap and separation using UMAP. |
| | SR, SSSR-shared and SSSR-scale-specific | Compare disease-direction vectors between scale pairs. |

SR, shared representation; SSR, scale-specific representation; SSSR, shared–scale-specific representation; SVM, support vector machine; UMAP, uniform manifold approximation and projection.

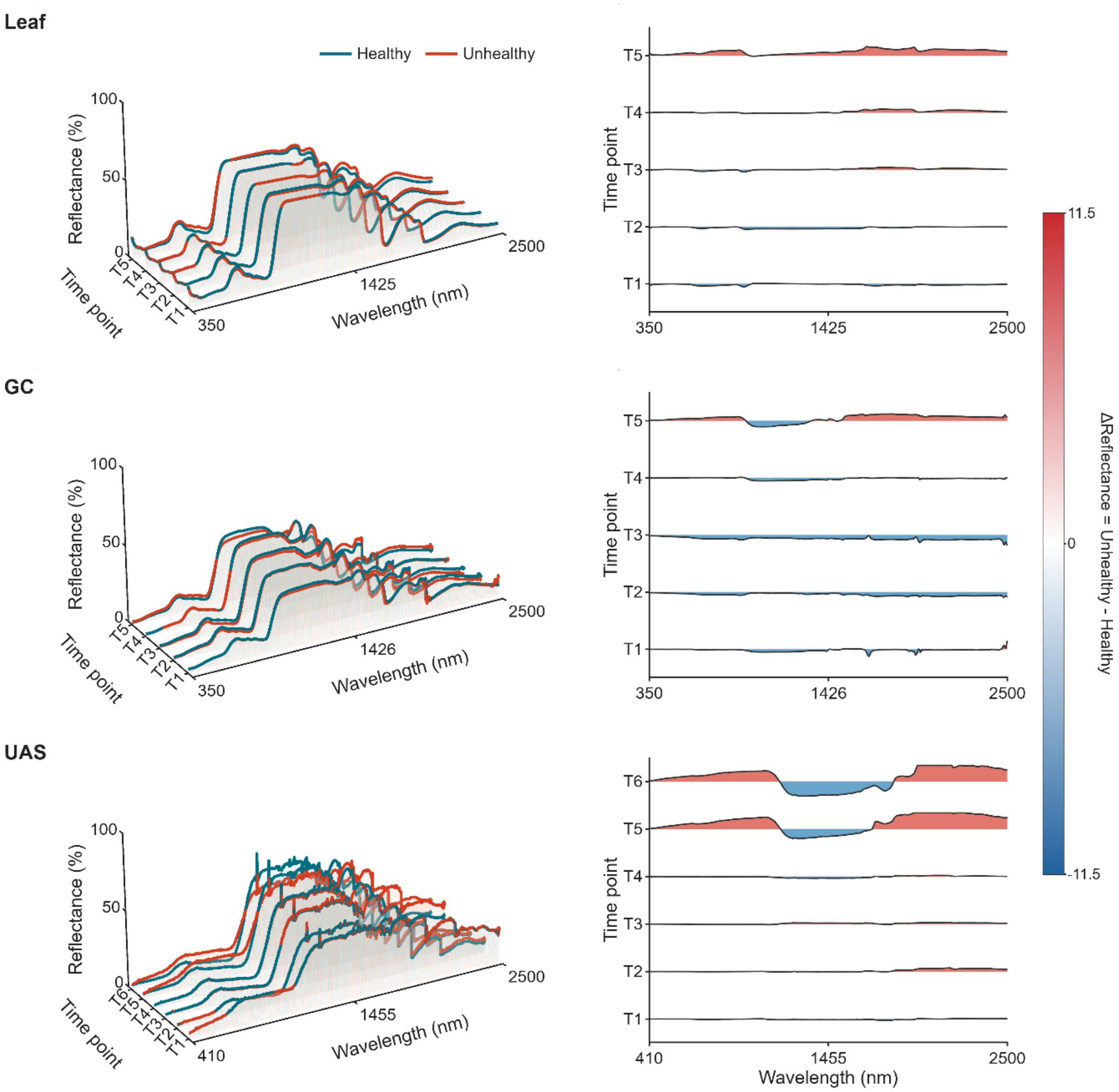


**Supplementary Fig. 2 | Spectral changes associated with disease across scales and time.** Mean reflectance spectra of healthy and unhealthy samples are shown for Leaf, GC and UAS across time (left). The corresponding reflectance difference between unhealthy and healthy samples is shown on the right, with red indicating higher reflectance in unhealthy samples and blue indicating lower reflectance.

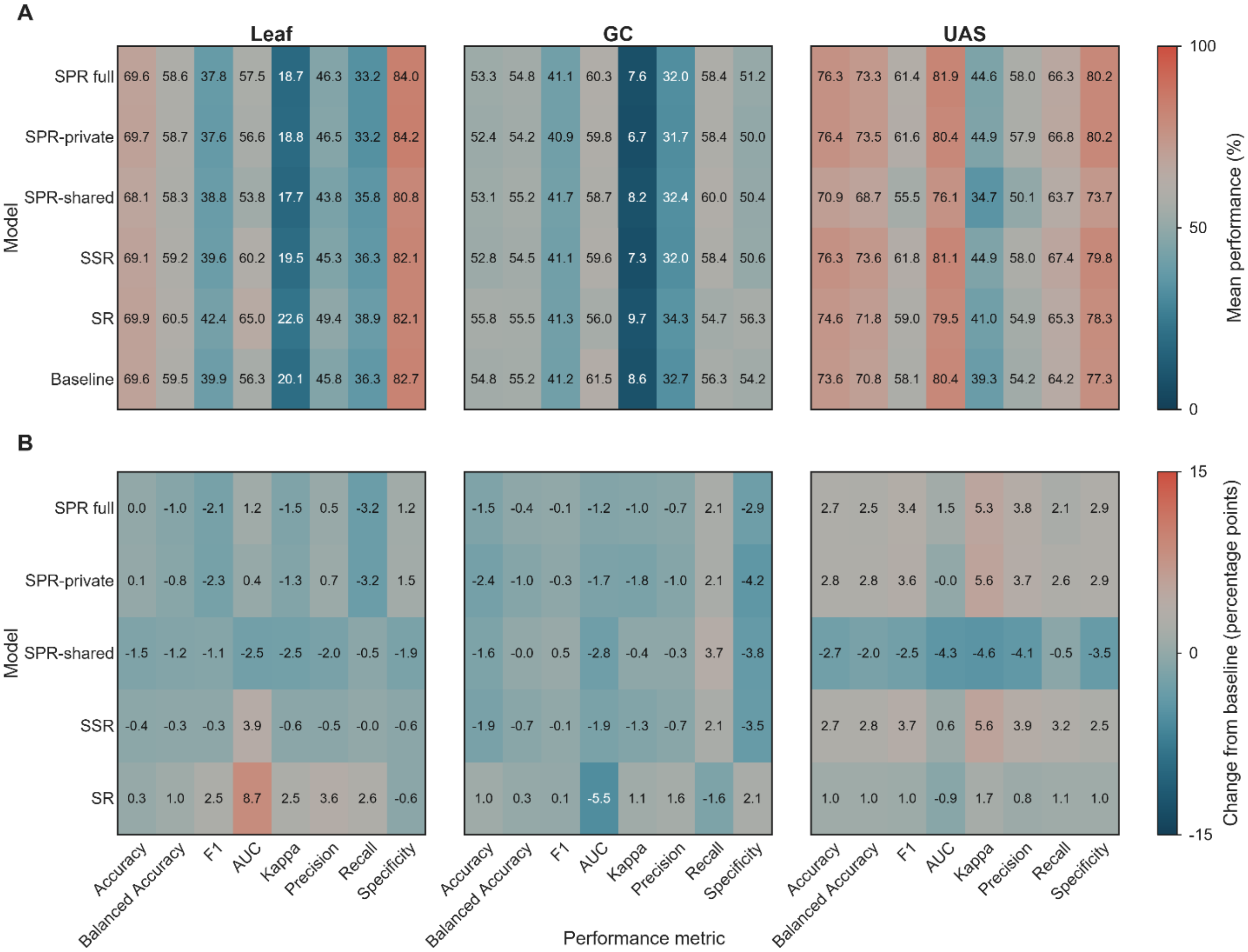


**Supplementary Fig. 3 | Within-scale disease discrimination across classification metrics**. a, Mean performance of the single-scale CNN–BiLSTM baseline, shared representation (SR), scale-specific representation (SSR), and shared–private representation (SPR) evaluated using shared (SPR-shared), private (SPR-private) and combined (SPR-full) embeddings at leaf, ground-canopy (GC) and uncrewed aerial system (UAS) scales. b, Corresponding changes relative to the baseline (percentage points). Columns show accuracy, balanced accuracy, F1-score, area under the receiver operating characteristic curve (AUC), Cohen’s kappa, precision, recall and specificity. Cell values indicate mean performance or differences in percentage points.
